# Integration of unexpected emotional cues in face-body compounds during implicit processing: a predictive coding perspective

**DOI:** 10.64898/2026.12.02.770526

**Authors:** Jianyi Liu, Yan Chen, Xueer Ma, Xiaobin Ding

## Abstract

The human brain efficiently integrates emotional cues from faces and bodies. However, the neural dynamics of this process under implicit predictive coding mechanisms are not fully understood. Using EEG and representational similarity analysis (RSA), we examined the neural dynamics of implicit processing of unexpected face-body expressions under varying environmental stability. Thirty-two participants passively viewed face-body compound stimuli across three oddball blocks (high-stability condition: neutral face-body compounds were presented with high probability to establish stable expectations, while emotional compounds were presented infrequently) and one equiprobable block (low stability: all emotional compounds were presented with equal probability). Emotional compounds included congruent (e.g., fearful face + fearful body), incongruent (e.g., fearful face + happy body), and uncorrelated (e.g., fearful face + neutral body) pairings. Our results revealed that in a stable environment, the brain rapidly forms distinct neural representations for body expression type and for the emotional congruence between face and body. This integrated representation emerged as early as 70 milliseconds after stimulus onset. We also found that environmental stability enhanced the neural representation strength for both body expression and consistency information. Moreover, we identified visual mismatch negativity (vMMN) responses between 170 and 360 milliseconds, demonstrating that prediction error signals were modulated by environmental stability. The amplitude of these vMMN responses was differentially modulated by bodily expression content or the specific face-body configuration across processing stages. Together, the findings illustrate how the brain preserves modality-specific details while constructing a unified emotional percept, which is exquisitely tuned by the statistical regularities of the environment.

## Introduction

Emotion recognition is an essential skill in human social interactions. As the primary visual cues for emotion, facial and bodily expressions are continuously and simultaneously received in real life. To process these intricate inputs efficiently, the brain must operate rapidly and with minimal energy, assigning different processing weights based on the significance of each cue. Crucially, it also integrates emotional information from diverse sources.

The mechanism of implicit processing supports low-energy, rapid emotional processing. It quickly processes the stream of emotional signals in the external environment by using few attention resources without explicit intention. This type of processing is commonly referred to as an automatic mechanism and is believed to be partially reflected in a neural response known as visual mismatch negativity (vMMN). vMMN is an event-related potential (ERP) component that is usually measured by the passive oddball paradigm in which different high and low probability events are presented to the observer as time series signals. In studies employing this paradigm, researchers simulate the continuous input of real-life situations by rapidly presenting sequences of various emotional cues, with each image displayed for approximately 150 milliseconds (e.g., face: Kimura et al., 2012; Stefanics et al., 2012; Vogel et al., 2015; Vogel et al., 2018; Kovarski et al., 2021; body: Ding et al., 2019, 2022). To further restrict observers’ attentional resources, they concurrently introduce irrelevant tasks (e.g., detecting changes in the fixation cross).

Importantly, current research findings indicate that this implicit processing mechanism does indeed assign varying response weights to different emotional signals. Specifically, response weight allocation appears to depend primarily on the predictability of emotional cues, environmental stability, and the salience of emotional content (for example, whether they indicate potential threats). The impact of predictability on the neural response to emotional signals is evident in the significant vMMN activities evoked by facial and bodily expressions observed in the classical oddball paradigm (Wu et al., 2017; Guo et al., 2020). In this paradigm, which includes frequently occurring standard stimuli (e.g., neutral faces) and occasionally occurring deviant stimuli (e.g., fearful faces), vMMN is operationally defined as the difference waveform obtained by subtracting the ERPs evoked in response to standard stimuli from those evoked by deviant stimuli. These deviant-minus-standard differences have been attributed to the amplification of prediction error (PE) towards unexpected (deviant) expressions and the attenuation of PE towards expected (standard) expressions (Friston, 2005; Stefanics et al., 2014, 2018). Similarly, studies using the reverse oddball paradigm have also confirmed the neural response advantage for unexpected emotional information (Stefanics et al., 2012; Ding et al., 2022). In this paradigm, a certain type of emotional cue serves both as a standard stimulus and as a deviant stimulus across different sequences.

The stability of the environment and the salience of emotional content can further modulate the neural response strength to unexpected expressions. Evidence for the former primarily comes from oddball paradigm containing equal probability sequences. In this paradigm, targe expressions are presented with the same low probability (e.g., 20%) in both the oddball sequence and the equiprobable sequence, making them unexpected emotional cues in both cases. The key distinction lies in the fact that the oddball sequence employs a single high-probability (e.g., 80%) expression to establish expectations (reflecting higher environmental stability). Conversely, the equiprobable sequence presents multiple other expressions, each occurring at the same probability as the target, in random order. This configuration prevents the formation of clear expectations about upcoming stimuli (indicating lower environmental stability). By calculating the difference in ERP activities evoked by targe expressions in the oddball sequence compared to those in the equiprobable sequence, researchers have also identified a significant vMMN response (Kovarski et al., 2017). This indicates that the same unexpected expression elicits a stronger prediction error response in an environment with clear patterns or regularities (Lacroix et al., 2024). Finally, regardless of whether the classic oddball paradigm or its modified versions are employed, studies have reported that the salience of emotional content has a further impact on the implicit processing mechanisms of unexpected emotional cues. Specifically, when serving as unexpected emotional cues, negative expressions (e.g., fear or anger) evoke larger vMMN amplitudes compared to neutral or happy expressions (Stefanics et al., 2012; Kovarski et al., 2017). The phenomenon referred to as negative bias effects is commonly believed to be associated with the prioritization of potentially threatening information for survival purposes (Liu, J., et al., 2024).

In reality, people are most commonly viewed as wholes, rather than as isolated faces or bodies (Hu et al., 2020). Researchers are increasingly shifting their attention from studying facial and body expressions individually to exploring how these aspects interact to grasp the genuine meaning of a person. To investigate this issue, researchers typically employ the paradigm of face-body composites (created by combining faces depicting different emotion types with body images at standardized size ratios) and examine the integration of facial and bodily cues in emotion perception. Studies on emotion classification tasks have demonstrated that body expressions can modulate the perception of facial expressions, and facial expressions likewise modulate body expressions (Willis et al., 2011; Kret et al., 2013; Lecker et al., 2019). Specifically, congruent expressions from faces and bodies improve categorization accuracy for both modalities, whereas incongruent expressions from faces and bodies impair judgments. Building on behavioral research, ERP studies have further elucidated the neural dynamics underlying the integration of facial and bodily expressions during emotion recognition tasks. Several ERP components associated with the integration process have been identified in pertinent studies, including P1 (observed at occipital electrodes), N200 (at frontal electrodes), and P300 (at centro-parietal electrodes). The research findings indicate that these components exhibit differential sensitivity to emotional congruence between facial and bodily expressions. Specifically, incongruent face-body compound stimuli evoke larger P1 (Meeren et al., 2005; Li, 2021) and N200 amplitudes (Gu et al., 2013; Chen et al., 2021) compared to congruent stimuli. Conversely, the P300 amplitude exhibits larger amplitude in response to congruent compounds than to incongruent ones (Gu et al., 2013; Wang et al., 2017). However, no research has investigated whether emotional information conveyed by faces and bodies can be implicitly integrated when presented with face-body compound stimulus sequences. Additionally, it remains unclear whether these implicit integration mechanisms are influenced by the environmental stability and emotional content.

A further issue is that traditional univariate analyses (e.g., ERP analysis) can only provide indirect evidence for the aforementioned integration mechanisms by comparing the average signal intensity between experimental conditions. Additionally, univariate analyses are not well-suited to disentangle the neural responses specific to facial expressions, bodily expressions, and their integrated processing, which limits the clarity and reliability of previous research conclusions. Representational similarity analysis (RSA), however, has the potential to address the shortcomings of traditional methods (Grootswagers et al., 2017). It takes into account the relationships among multiple variables (e.g., channels in EEG) and, on that basis, characterizes the temporal dynamics of neural representations of corresponding attribute information by fitting the distances of specific attribute features (e.g., whether the emotional categories are consistent) between items (stimuli or conditions) with the distances in EEG signal characteristics (e.g., amplitude values across multiple channels) across these items. More recently, researchers have employed the RSA method to explore the temporal dynamics of neural representations of emotional category information during the processing of isolated faces (Li et al., 2022; Xu et al., 2024) or bodies (Liu, S., et al., 2024). Considering the circumplex model of affect (Russell, 1980), which posits that emotions can be characterized by varying levels of valence and arousal, some of these studies have further investigated the temporal intricacies of how neural patterns encode variations in both valence and arousal during face perception tasks.

The findings suggest that neural representations of emotional categories, valence and arousal, can be independently established at the early processing stages (Li et al., 2022; Xu et al., 2024; Liu, S., et al., 2024). Moreover, Li et al. (2022) reported that during the processing of emotional information, arousal is extracted more quickly than valence and persists for a longer duration. However, it remains unclear whether emotional categories, valence, and arousal can be independently extracted during the implicit processing of face-body compounds; whether specific neural representations exist for the relationship between bodily and facial emotional information; and what the temporal dynamics of these representations are.

The current study aims to systematically investigate the implicit processing mechanisms involved in the perception of whole-person, considering faces and bodies as unified entities. It particularly focuses on two key questions. The first question examines whether emotional information from faces and bodies maintains independent neural representations while also generating an integrated representation during implicit processing of unexpected face-body compounds. If present, what are the temporal dynamics of these neural representation activities? The second question explores potential modulatory effects of environmental stability and emotional content on both the intensity of the aforementioned neural representations and the magnitude of prediction error signals (vMMNs). To achieve these research purposes, we adopted a passive oddball paradigm that included equal probability sequence. The stimulus materials comprised four types of face-body compound images: 1) neutral compounds, featuring neutral faces combined with neutral bodies; 2) uncorrelated compounds, where the body expressions were neutral and thus unrelated to the emotional type of the faces; 3) incongruent compounds, wherein the emotional classifications of the facial and body expressions were inconsistent; and 4) congruent compounds, in which the emotional classifications of the facial and body expressions were consistent. In the oddball sequence, neutral compounds frequently appear (standard stimulus, probability of occurrence p = 4/6) to establish a corresponding expectation. Meanwhile, each oddball sequence includes two deviant combinations from one of the other three compound categories, with each combination presented at p = 1/6 (thus creating three distinct oddball sequences). Conducting RSA on these sequences can reveal how unexpected facial and bodily emotional information, as well as their interrelationships, are reflected in neural representations in high stability environment. Conversely, because in the equal probability sequence the six emotional face-body combinations are presented randomly with equal probability (p = 1/6), with neutral-neutral compounds excluded, RSA of the corresponding data reveals the neural representations of various types of information under low stability environment. Subsequently, by calculating the differences in ERPs evoked by various stimuli in the two sequences (i.e., investigating the vMMN responses), or by comparing the differences in the strength of representation of various types of information, we can determine the modulatory effects of environmental stability and emotional content on corresponding implicit integration mechanisms.

## Materials and methods

### Participants

Thirty-two healthy participants (24 female, 8 male) aged 17 to 19 (18.03 ± 0.69), with normal or corrected-to-normal vision took part in the study. The participants included in this study were all right-handed, and none of them had a history of psychiatric or neurological conditions. All participants were recruited from the undergraduate student population at Shaanxi Normal University and paid 50 yuan for their participation. All participants gave oral and written, informed consent in accordance with procedures approved by the ethics committee of the School of Psychology, Shaanxi Normal University.

### Stimuli and Procedure

The body stimuli were 9 gray-scale photographs taken from the Bochum Emotional Stimulus Set (BESST, Thoma et al., 2013). The images contained three identities (3 male) and three different expressions for each identity (neutral, happy and fearful). Face stimuli were 9 gray-scale photographs from the NimStim Set of Facial Expressions (Tottenham et al., 2009). Three male identities were used, and each identity had neutral, happy and fearful expressions. To control low-level image properties, we used the SHINE toolbox (Willenbockel et al., 2010) to equate the luminance and spatial frequency content of grayscale images of the selected photographs.

An additional group of 50 paid healthy college students (25 female, mean age = 18.73 years, SD = 1.73 years) were recruited to rate the valence and arousal of each face and body images (7-point rating scale). The body images employed in this study significantly differed in valence, *F*(2, 147) = 230.00, *p <* 0.001, *η^2^_p_* = 0.76 (*M* ± *SD*, happy: 5.47 ± 0.64; neutral: 3.74 ± 0.53; fearful: 2.65 ± 0.79) and also differed significantly in arousal, *F*(2, 147) = 17.87, *p <* 0.001, *η^2^_p_* = 0.20; happy (4.03 ± 1.17, *p <* 0.001) and fearful (4.07 ± 1.23, *p <* 0.001) bodily expressions had higher arousal than neutral ones (2.76 ± 1.34), while there was no significant difference between happy and fearful bodies (*p* = 0.87). Additionally, significant differences were found in valence among different facial expressions, *F*(2, 147) = 134.53, *p <* 0.001, *η^2^_p_* = 0.65 (*M* ± *SD*, happy: 5.33 ± 0.99; neutral: 4.05 ± 0.48; fearful: 2.69 ± 0.85), as well as in arousal, *F*(2, 147) = 59.28, *p <* 0.001, *η^2^_p_* = 0.45 (*M* ± *SD*, happy: 4.45 ± 1.23; neutral: 2.63 ± 1.31; fearful: 5.03 ± 0.84).

Face–body compound stimuli were created by using photoshop software. According to a previous representative study (Poyo Solanas et al., 2018), the faces and bodies were cut out and carefully sized and combined in realistic proportions (face-body ratio of around 1:7) to create three new “identities”. Seven categories of compound stimuli were made, each containing the three different identities (see Fig. 1A): two category of uncorrelated compounds for which body provided no additional emotional cues for facial expression (i.e., fearful faces combined with neutral bodies, FN stimuli; and happy faces combined with neutral bodies, HN stimuli); two category of incongruent compounds for which facial and bodily expression did not match (i.e., fearful faces combined with happy bodies, FH stimuli; and happy faces combined with fearful bodies, HF stimuli) and two category of congruent compounds with matching facial and bodily expressions (i.e., fearful faces combined with fearful bodies, FF stimuli; and happy faces combined with happy bodies, HH stimuli). Finally, there is a category of compound stimuli that contain no emotional information (i.e., neutral faces combined with neutral bodies, NN stimuli). In the subsequent data analysis, attention was primarily directed towards the first six categories of compound stimuli, with the NN stimuli being excluded. These six categories collectively included a total of 18 stimuli.

**Figure 1.**
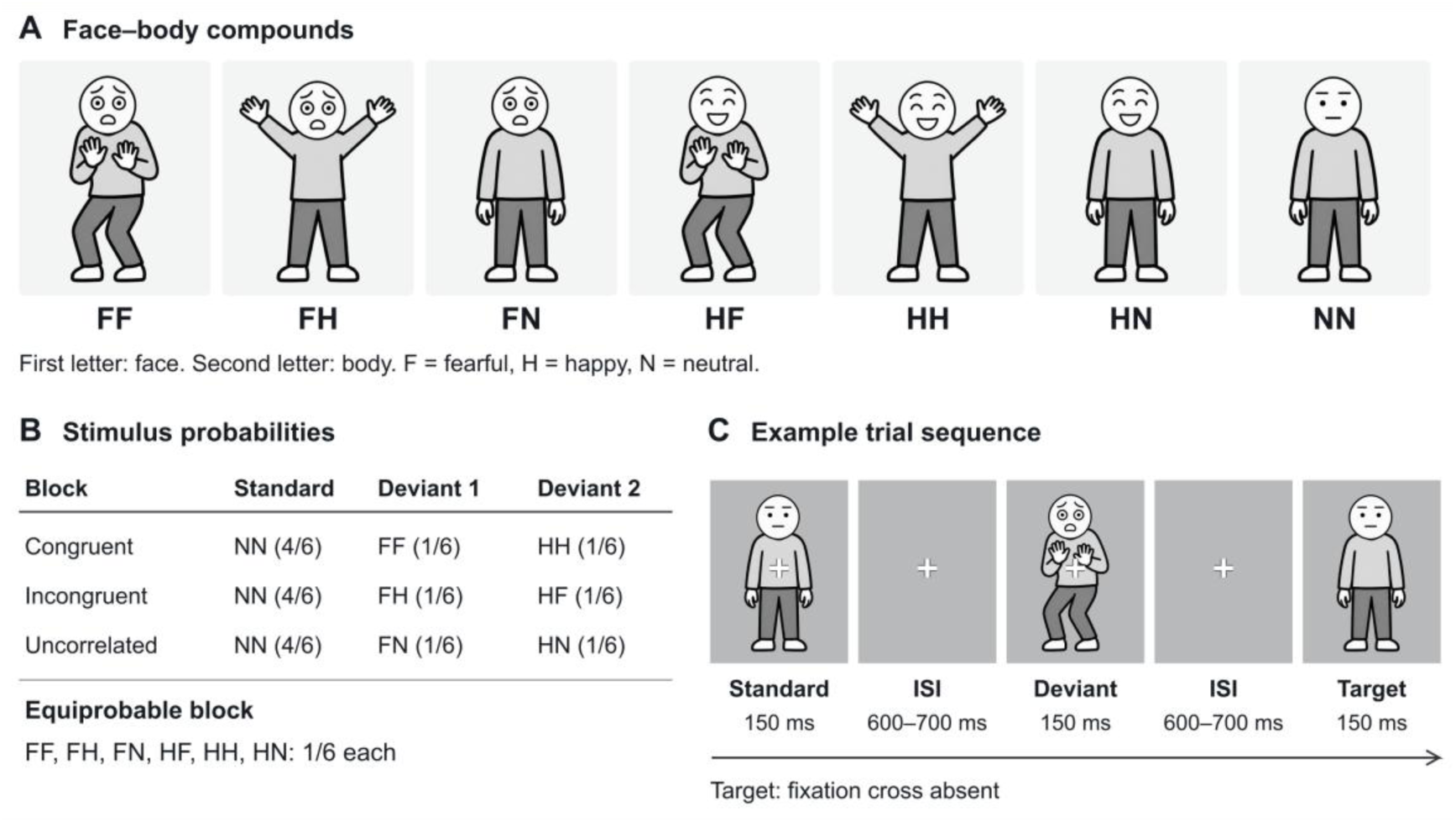
Experimental design. A) AI-assisted schematic drawings illustrate the seven face–body conditions. Participants viewed photographic compounds made from NimStim faces (Tottenham et al., 2009) and BESST bodies (Thoma et al., 2013). The first letter denotes the facial expression and the second the bodily expression (F = fearful, H = happy, N = neutral). B) Stimulus probabilities in the three oddball blocks and the equiprobable block. C) Example from an oddball block. Each compound appeared for 150 ms, followed by a 600–700 ms interstimulus interval (ISI). Participants pressed a button when the white fixation cross disappeared.

The experimental procedure consisted of three oddball blocks (each block contains 540 trials) and an equal probability block (contains 540 trials; see Fig. 1B). Each oddball block includes two types of deviant stimuli (dev; probability of occurrence p = 1/6) and one type of standard stimuli (std; p = 4/6). All the standard stimuli were NN stimuli, while the deviant stimuli were FN stimuli and HN stimuli (uncorrelated compounds), FH stimuli and HF stimuli (incongruent compounds), and FF stimuli and HH stimuli (congruent compounds), respectively. In the equal probability block, the six types of stimuli except NN are presented with the same occurrence probability (equiprobable stimuli; p = 1/6). Within each block, the trial order was fully randomized, and the order of oddball blocks was also randomized while the equal probability block was implemented at the beginning. In each trial within different blocks, the stimulus was presented for 150 ms (the three identities of each type of compounds were presented randomly at preset probabilities), and then a gray image was inserted, lasting for 600–700 ms, at a random time between trials (Fig. 1C). Most of the compound images had a white cross in the same position as the gray images, but in some of the trials, the white cross on the compound images disappeared (target; the probability of disappearance is 0.1). The task throughout the experiment was to maintain attention on the disappearance of the cross and promptly press the button upon its vanishing (Kovarski et al., 2022). In the oddball block, the deviant stimulus does not occur consecutively, and the cross only disappears on the standard stimulus. In addition, the cross does not disappear in the previous stimulus in which the deviant stimulus occurs. In the equal probability block, the cross may disappear on any stimulus. Participants sat comfortably in an armchair at a distance of 60 cm from the screen, and they were given a break for each block they completed. Using the E-prime software, body posture images were presented in the central visual field (visual angle: horizontally = 1.6°, vertically = 2.6°).

### Electroencephalography recording and preprocessing

Electroencephalography (EEG) signals were acquired using WaveGuard electrode caps with 64 Ag/Ag–Cl electrodes and a DC amplifier (ANT Neurosystems, Enschede, The Netherlands) with a sampling rate of 1000 Hz. During recording, impedances were kept below 10 kΩ, channels were referenced to CPz, and AFz served as ground.

Offline preprocessing, artifact removal, and data quality assessment was carried out via the Harvard Automated Processing Pipeline for EEG (HAPPE) in MATLAB (Gabard-Durnam et al., 2018). A spatially distributed subset of channels providing whole-head coverage was processed (excluding the EOG, M1 and M2 channels). HAPPE’s artifact removal steps included bad channel rejection, removal of 50 Hz electrical noise through CleanLine’s multi-taper approach (Mullen, 2012), and participant artifact rejection (e.g., eye blinks, movement) through wavelet-enhanced ICA with automated component rejection via EEGLAB and the Multiple Artifact Rejection Algorithm (Winkler et al., 2015). Post-artifact rejection, any channels removed during the bad channel rejection were repopulated through spherical interpolation to reduce spatial bias in re-referencing. After filtered with a 0.1–100 Hz (low cutoff frequency is discouraged for multivariate analyses, Grootswagers et al., 2017; van Driel et al., 2021; therefore, we set the current filtering frequency band with reference to Chen et al., 2022) digital Butterworth bandpass filter with a 12 dB/oct roll-off, the EEG data were then re-referenced to the average reference and mean signal detrended. Epochs were created from 100 ms pre-stimulus to 600 ms post-stimulus for each trial and baseline corrected using the first 100 ms. Any epochs with retained artifact were rejected using amplitude criteria (± 100 μV). The average trial number of accepted epochs for deviant FN, equiprobable FN, deviant HN, equiprobable HN, deviant FH, equiprobable FH, deviant HF, equiprobable HF, deviant FF, equiprobable FF, deviant HH, and equiprobable HH stimuli were 28.14 (*SD* = 2.68), 25.55 (*SD* = 1.91), 27.9 (*SD* = 2.74), 25.38 (*SD* = 2.07), 28.06 (*SD* = 2.44), 25.44 (*SD* = 1.90), 28.20 (*SD* = 2.37), 25.65 (*SD* = 1.93), 27.64 (*SD* = 3.06), 25.69 (*SD* = 1.87), 27.72 (*SD* = 2.74), and 25.61 (*SD* = 1.64), respectively.

### Decoding analysis

Multivariate time-series decoding was separately applied to each pair of compound stimuli in oddball and equal probability block (153 pairs in each block; (18 - 1) × 18/2) using support vector machine (SVM) classification, as well as functions from the CoSMoMVPA Toolbox (Oosterhof et al., 2016) and LIBSVM (Chang and Lin, 2011) in MATLAB 2020b (MathWorks, MA, USA). Classification was performed using the voltage values of all channels for each subject separately in a temporal-resolved manner (see Fig. 2A). For each classification, the data were randomly divided into 10 folds, and subsequently a SVM classifier was trained on data from 9 folds while being tested on the remaining fold. The classification was performed until each fold had been left out exactly once. This process was repeated 100 times, and accuracies were averaged across these repetitions. In each classification, a maximum of 54 trials (some trials were removed during preprocessing) were included in the training set (27 trials for each stimulus) and 6 trials were used for testing (3 trials for each stimulus). Prior to classification, principal component analysis (PCA) was applied to reduce the dimensionality of the data. Specifically, PCA was performed on the training data for each classification, and then projected onto the testing data. For each PCA, we selected the set of components that explained 99% of the variance of the training data. As a result, we obtained an 18 × 18 decoding matrix at each time point, which is called the neural representational dissimilarity matrix (RDM; see Fig. 2B). The RDM was symmetric, and its diagonal was not defined.

**Figure 2.**
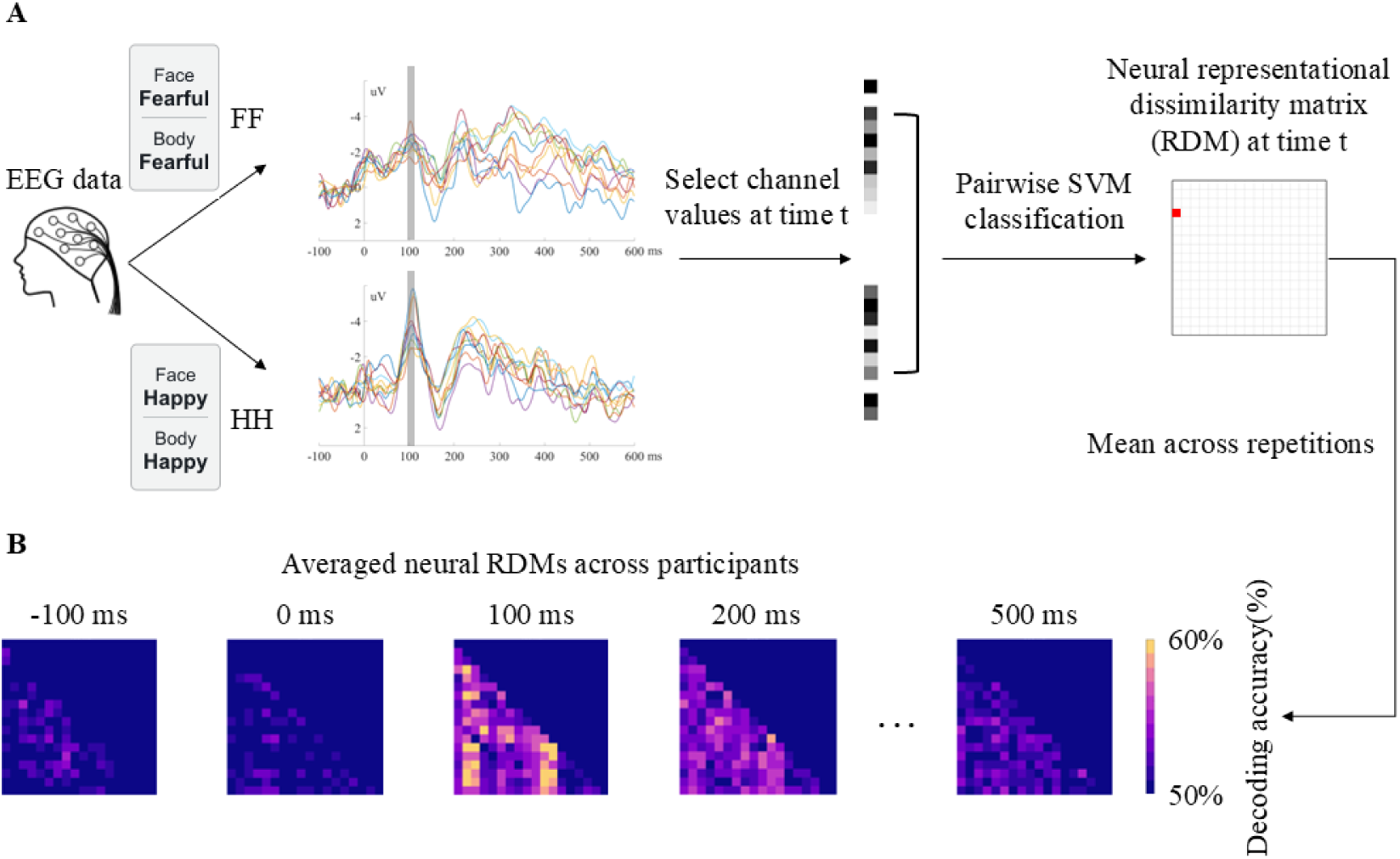
Schematic for time-resolved multivariate decoding analysis. A) Analyses were performed in a time-resolved manner separately for each subject. For each time point *t*, we collected the signals from all channels of all trials corresponding to each pair of compounds (e.g., the FF and HH conditions shown in panel A). Then we performed pairwise cross-validated SVM classification to obtain the decoding accuracies. This process was repeated 100 times and finally the average decoding accuracy between compounds was placed in the corresponding position in the 18 × 18 neural RDM (e.g., the location marked by the red box). B) Group-averaged neural RDMs at -100, 0, 100, 200, and 500 ms relative to the stimulus onset. Abbreviations: FF fearful faces combined with fearful bodies, HH happy faces combined with happy bodies.

### Representational similarity analysis

We used RSA to investigate the representation of facial expression, body expression and face-body interactions in the EEG data. We constructed a series of model RDMs (18 × 18 binary matrices) based on experimental design to fit the neural RDM obtained in decoding analysis (Fig. 3, Column 2). In the model RDMs of facial and body expression type, 1 corresponded to a comparison between emotional category (e.g., happy vs. fear, and happy vs. neutral for the body expression model), and 0 corresponded to a comparison within category stimuli (e.g., happy vs. happy, fear vs. fear, and neutral vs. neutral for the body expression model). In our face-body compound stimuli, the interaction effect types include consistent (e.g., FF), inconsistent (e.g., FH), and irrelevant (e.g., FN). Therefore, in the model RDMs of face-body consistency, 1 corresponded to a comparison of consistent and inconsistent stimuli, 0.5 corresponded to a comparison of irrelevant stimuli and others, and 0 corresponded to a comparison within the interaction category (e.g., consistent vs. consistent stimuli). We also calculated the Euclidean distance between any two compounds according to the ratings before the formal experiment, which resulted in four models of RDMs that corresponded to the face valence, face arousal, body valence, and body arousal dimensions of our stimuli (Fig. 3, Column 3 and 4).

**Figure 3.**
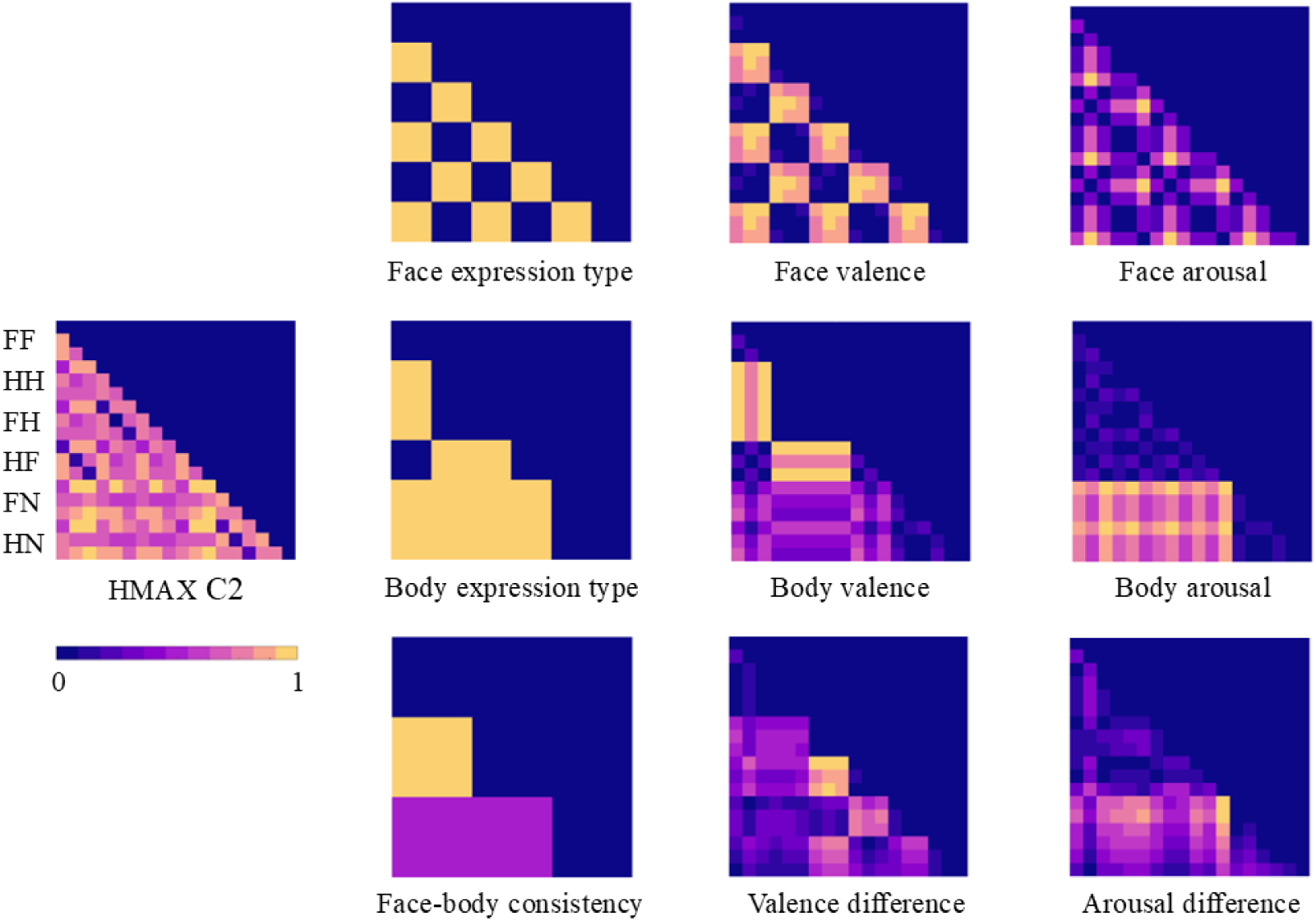
Schematic for the model RDM.

Corresponding to the consistency dimension (face-body interactions) in binary model RDMs, we further calculated the RDMs of the difference between face and body ratings (the valence or arousal score of the face are subtracted from the valence or arousal score of the body). Thus, the valence difference RDM and the arousal difference RDM can be obtained. In addition, to exclude the contribution of the low-level features of the compound images to the RSA results, a low-level feature model was built, in which the HMAX model described by Serre et al. (2005) was used. The features extracted from each of the 18 compound images were computed in the C2 layer. We then calculated the Euclidean distance to measure the difference between the HMAX units of each pair of images, resulting in an 18 × 18 RDM (Fig. 3, Column 1). In line with previous conventions (Muukkonen et al., 2020; Li et al., 2022; Xu et al., 2024), we assessed the extent to which the model RDMs explained the EEG RDMs by computing partial Spearman’s *ρ* between the EEG RDMs and each model RDM across time points. This approach statistically isolated the unique contribution of each model while controlling for the influence of the other model RDMs. In this way, we can obtain the partial correlation coefficients corresponding to oddball block and equal probability block. These partial correlation coefficients served as an indicator of the time course of different emotional information dimensions in the EEG data. In order to detect the difference in the representation strength of each dimension between the oddball and the equal probability block, we calculated the difference of all partial correlation coefficients of each subject under two conditions (oddball minus equal probability).

For statistical inference, we performed a non-parametric statistical approach for all RSA results which did not depend on assumptions of the data distributions (Nichols and Holmes, 2002). Using the maximum cluster size method, significant temporal clusters were defined as adjacent time points that all exceed a statistical cutoff (cluster-defining threshold). This cutoff was determined through a sign permutation test according to the distribution of t-values from 10000 permutations of the measured correlation values. The 95th percentile of the t-value distribution was used as the cluster-defining threshold of each time point (equivalent to *p* < 0.05, one-sided). To identify significant clusters, we determined the 95th percentile of maximum cluster sizes across all permutations (i.e., cluster-corrected significance level *p* = 0.05). This approach provided us with significant temporal clusters in which correlation showed significant effects.

### Temporal generalization analysis

To investigate whether different emotional information representations remained stable or changed over time, we conducted the temporal generalization analysis, which is a two-dimensional extension of the decoding analysis above. This analysis was done by applying the SVM classifier trained at a specific time point (i.e., training time) to all the other time points (i.e., generalization time). When a classifier trained on *t*_1_ data significantly outperforms chance at *t*_2_, it indicates that the underlying neural representations are stable and generalize across these timepoints, whereas failure to maintain classification accuracy suggests representational dynamics over time. The analysis generated neural RDMs by training at time *t*_1_ and testing at time *t*_2_, covering all possible combinations of *t*_1_ and *t*_2_. For image decoding, we computed the average values within each neural RDM to obtain a temporal generalization matrix (TGM). Furthermore, we calculated the partial Spearman’s *ρ* between neural RDMs and model RDMs, and assigned the resulting correlation values to the TGM for each emotional information dimension, thereby separately isolating and identifying the unique temporal generalization patterns for each type of emotional information.

To identify significant clusters in each TGM, we revealed significant clusters by extending the non-parametric approach (cluster-based) to two-dimension. Cluster-defining threshold and cluster-corrected significance level were both set to *p* = 0.05.

Visual mismatch negativity (vMMN) extraction and statistical analysis

For the vMMN analyses, the preprocessed data were additionally bandpass filtered between 0.1 and 40 Hz (a similar analytical approach is described in Chen et al., 2022). The differential waveform of each category of face–body compounds were obtained by subtracting the ERPs of the corresponding equiprobable stimuli from the ERPs of the corresponding deviant stimuli. This method allows the comparison of ERPs that are evoked by physically identical stimuli (Stefanics et al., 2014).

To ascertain the presence of prediction error responses, we employed a data-driven approach to examine vMMN activities. Using a cluster-based permutation test (Maris & Oostenveld, 2007), we then analyzed significant differences between ERPs evoked by deviant and equiprobable stimuli. This analysis was implemented in MATLAB via the FieldTrip toolbox (Oostenveld et al., 2011). Differential waveforms were computed across two regions of interest (ROIs): left (P7, PO7, O1) and right (P8, PO8, O2) posterior occipito-temporal electrodes. Electrode selection followed prior studies (e.g., Hu et al., 2020; Kovarski et al., 2021). For each time point (0–600 ms) within these ROIs, clusters were defined as ≥ 2 consecutive time points where *t*-values (two-tailed *t*-tests) exceeded a cluster-forming threshold (α = 0.025). The number of permutations was established at 5000, with the adjusted significance level set at 0.05. Specifically, if the probability of error in the clustering level for a given cluster fell below 0.05, it was inferred that significant effects were present during the corresponding period, indicating the identification of effective vMMN activities. For each negative cluster, we report the temporal extent, cluster mass (defined as the sum of *t*-values), and the associated *p*-value.

Under the guidance of permutation test results, cluster averages from significant clusters evoked by the compound stimuli were computed and analyzed by repeated measures ANOVA. The within-subject factors were facial expression type (fear vs. happy) × body expression type (fear vs. happy vs. neutral) × hemisphere (left vs. right).

## Results

### Behavioral results

The mean hit rates and mean false alarm rates of the button presses as well as the mean press latencies of correct responses for each experiment are summarized in Table 1. The high hit rates (˃ 80%) and low false alarm rates (< 1%) indicated that the participants were able to accurately focus their attention on the task for detecting cross disappearance.

**Table 1.**
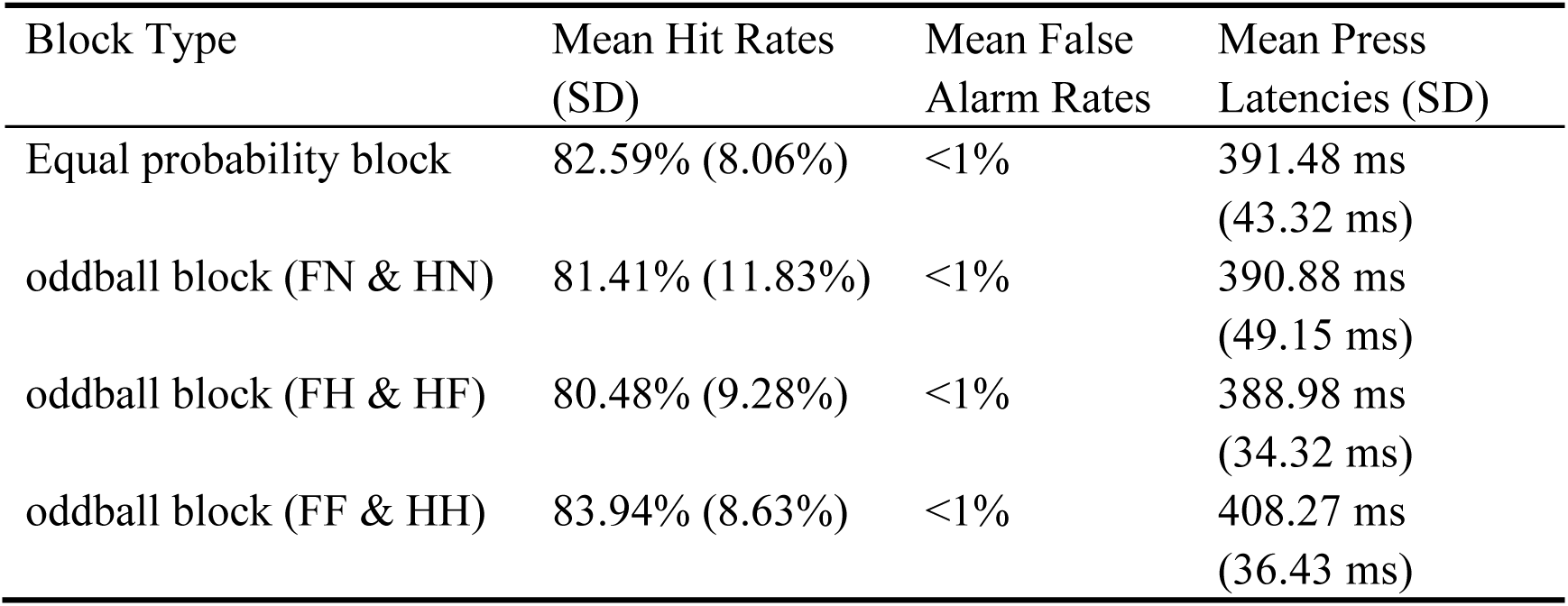
Behavioral results.

| Block Type | Mean Hit Rates (SD) | Mean False Alarm Rates | Mean Press Latencies (SD) |
|---|---|---|---|
| Equal probability block | 82.59% (8.06%) | <1% | 391.48 ms (43.32 ms) |
| oddball block (FN & HN) | 81.41% (11.83%) | <1% | 390.88 ms (49.15 ms) |
| oddball block (FH & HF) | 80.48% (9.28%) | <1% | 388.98 ms (34.32 ms) |
| oddball block (FF & HH) | 83.94% (8.63%) | <1% | 408.27 ms (36.43 ms) |

Temporal dynamics of face-body compounds perception unveiled by RSA

Firstly, we conducted an RSA analysis of the neural activities elicited by compound stimuli in the oddball block. The results revealed the time course of the representations of body expression type (significant time points: 80–470 ms; see Fig. 4A), body valence (140–180 ms; see Fig. 4B), face-body consistency (70–130 ms, 150–180 ms, and 200–560 ms; see Fig. 4A), and valence difference (400–450 ms; see Fig. 4B). All cluster-corrected sign permutation test, cluster definition threshold *p <* 0.05, cluster-corrected significance level *p <* 0.05.

**Figure 4.**
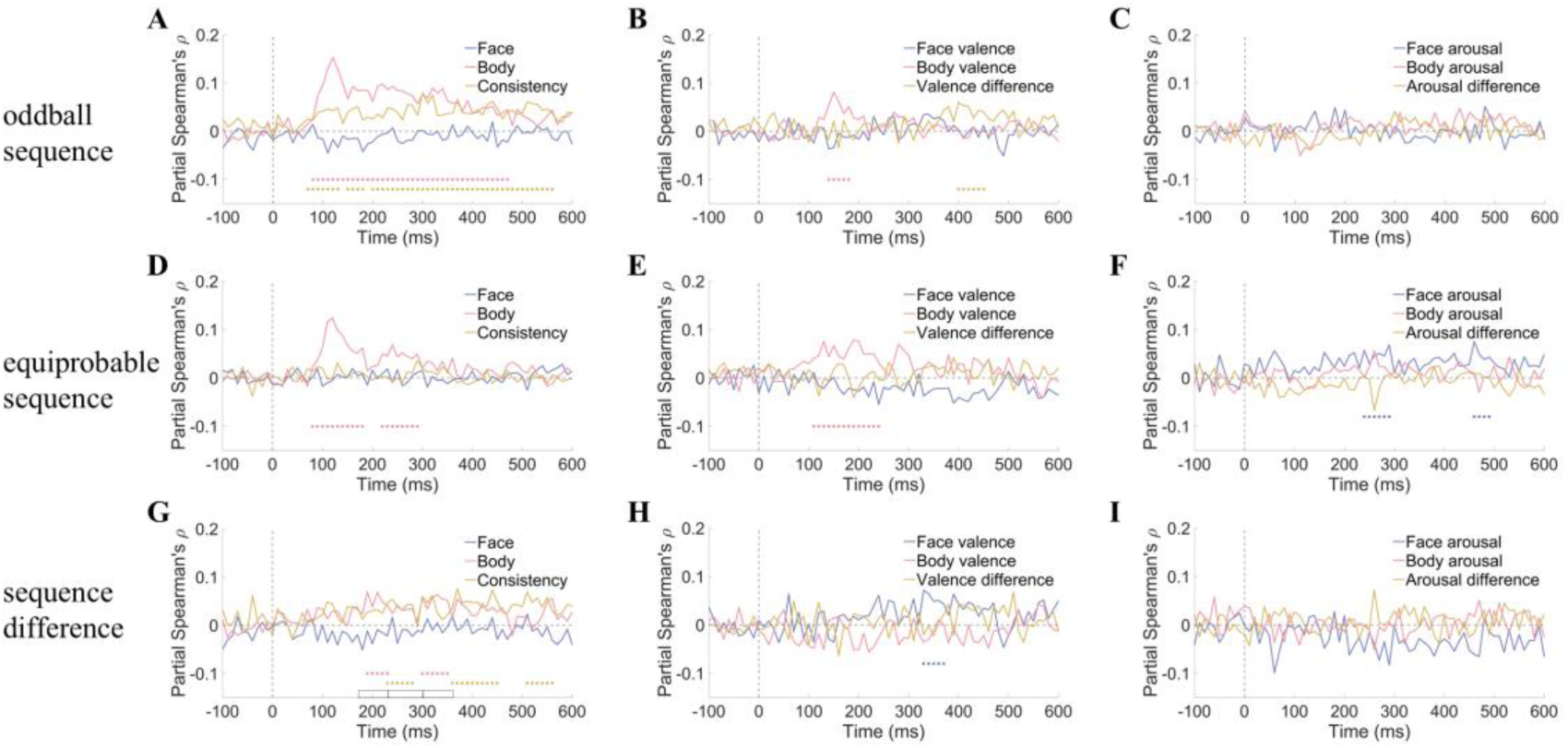
Time course of partial Spearman correlations between neural RDMs and various model RDMs. Rows 1 to 3 correspond to the RSA results for the oddball block, the equal-probability block, and the difference between the two blocks, respectively.

Subsequently, we conducted an RSA analysis of the neural activities elicited by compound stimuli in the equal probability block. We obtained the representation dynamics of body expression type (80–180 ms and 220–290 ms; see Fig. 4D), body valence (110–240 ms; see Fig. 4E), and face arousal (240–290 ms and 460–490 ms; see Fig. 4F).

Further information was provided by statistical analysis of the differences in neural representation between the two conditions. The results show that the body expression type (190–230 ms and 300–350 ms; see Fig. 4G), face-body consistency (230–280 ms, 360–450 ms, and 510–560 ms; see Fig. 4G), and face valence (330–370 ms; see Fig. 4H) information in oddball condition can be more strongly predicted by neural patterns than those in equal-probability condition. Since neural representations of face valence were absent in the oddball sequences, this significant effect likely stems from the negative correlation coefficients observed for face valence in the equal probability sequence. Consequently, we do not discuss this result further.

Temporal generalization of neural representations across emotional information dimensions

Both block types showed a prominent diagonal pattern in the TGM for face-body compound image decoding, suggesting that the neural representations distinguishing different images were dynamically updated over time (see Fig. 5A for the oddball block, Fig. 5E for the equal probability block).

**Figure 5.**
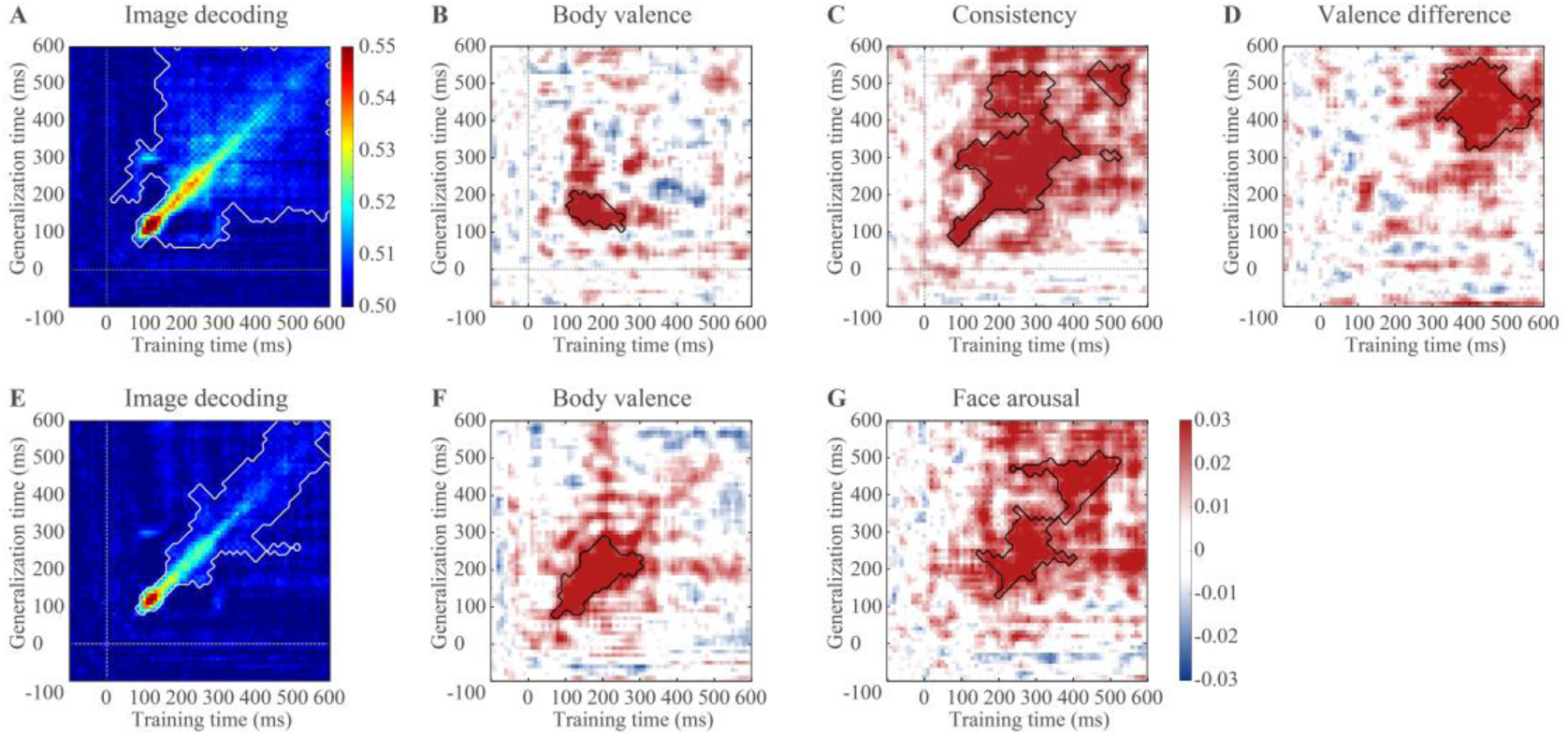
Temporal structures of neural representations for emotional information dimensions that yielded significant effects, as revealed by temporal generalization analysis. Rows 1 to 2 correspond to the results for the oddball block and the equal-probability block, respectively. The x-axis shows the training time relative to the stimulus onset for SVM classifiers, while the y-axis indicates the testing time. Color bars indicate decoding accuracy (for image decoding) or partial Spearman’s *ρ* between neural RDMs and model RDMs (for each emotional information dimension). Horizontal and vertical dotted lines denote the stimulus onset. The white or black outline indicates significant clusters (cluster-based permutation test; cluster-defining threshold *p* < 0.05; cluster-corrected significance level *p* < 0.05).

In the oddball block, the TGM for the consistency dimension exhibited an initial diagonal pattern between 70 and 150 ms, followed by a significant off-diagonal pattern emerging around 100–150 ms and persisting until approximately 500 ms. A subsequent period of high generalizability occurred between 450–550 ms (Fig. 5C). For the body valence dimension, the TGM displayed an off-diagonal pattern spanning 150–250 ms (Fig. 5B), while valence differences showed a later off-diagonal pattern within the time window of 350–550 ms (Fig. 5D). No significant temporal generalization was observed for body expression type, potentially due to limited decoding power.

In the equal probability block, we found that the temporal generalization of the body valence dimension emerged at about 80–100 ms and generalized about 300 ms away from their training time (Fig. 5F). For the face arousal dimension, significant generalization appeared at 150–200 ms, persisted until 350 ms, and subsequently recurred within the 350–500 ms window (Fig. 5G). Consistent with findings from the oddball block, body expression type failed to show significant temporal generalization.

The temporal generalization results largely align with the temporal patterns observed in the RSA (one-dimensional) analysis, with the exception of body expression type. The remaining emotional information dimensions that did not yield significant results in the one-dimensional RSA analysis also showed no significant temporal generalization effects.

### vMMNs results

#### Permutation test

According to a cluster-based permutation test, the vMMN effects were identified for various compound stimuli across ROIs in the left and right hemisphere, respectively (Fig. 6). Table 2 presents the results of the permutation test. In general, these vMMN activities evoked by face–body compounds were observed within a time window ranging from approximately 170 ms to 360 ms.

**Figure 6.**
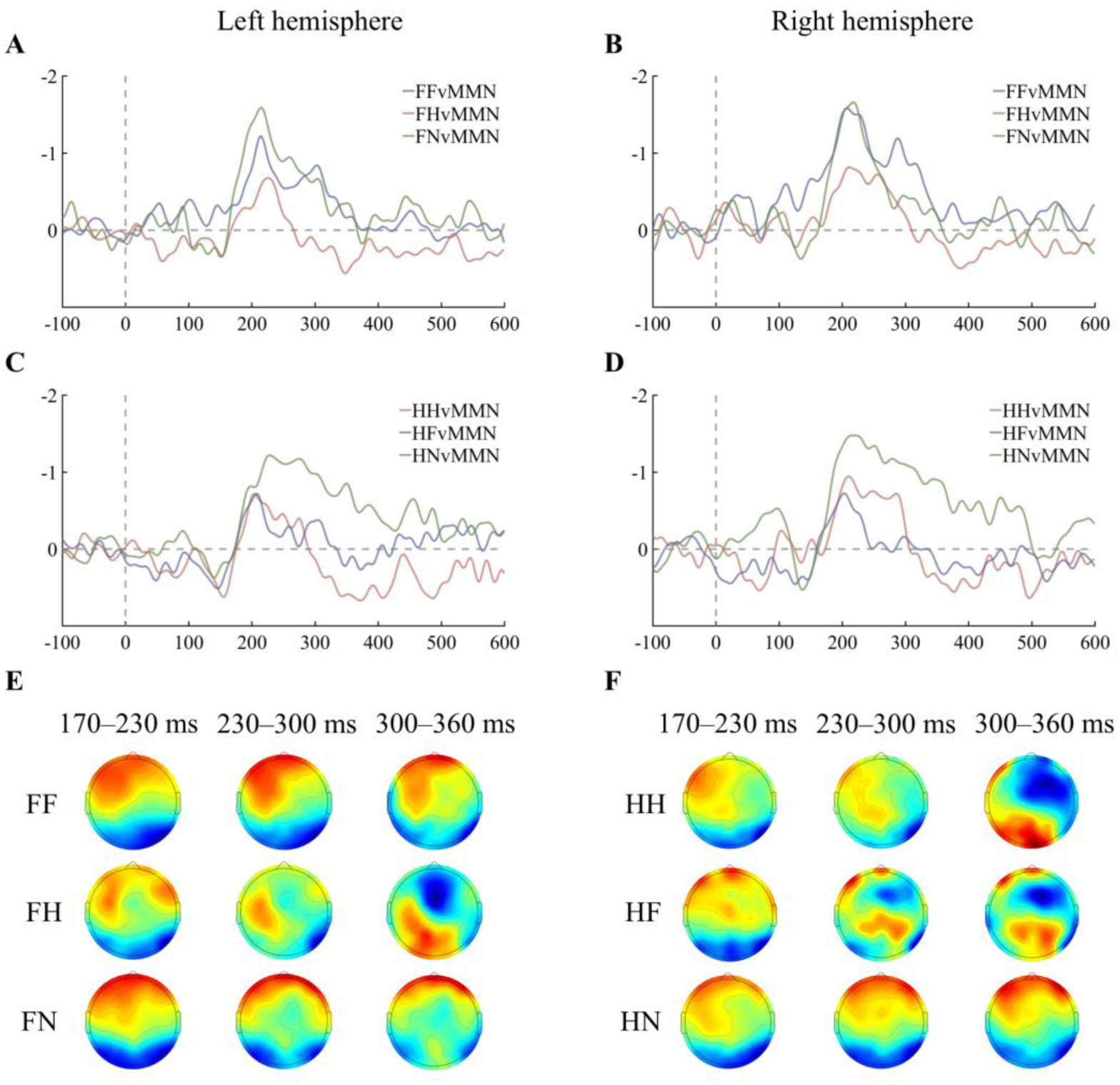
Sensory vMMNs for each face-body compound over parieto-occipital electrodes. A, B) Grand-average vMMN at left and right electrodes evoked by FF, FH, FN compounds. C, D) Grand-average vMMN at left and right electrodes evoked by HH, HF, HN compounds. E, F) Two-dimensional scalp topographies showing mean activity in selected time windows (170–230 ms, 230–300 ms and 300–360 ms) for each compounds.

**Table 2.** The time window of existing vMMN responses in different ROIs tested by a nonparametric cluster-based permutation test.

| **vMMN responses** | **ROIs** | **Time windows** | ***P* value** | **Cluster mass** |
|---|---|---|---|---|
| FF-vMMN | left | 185–315 ms | 0.0040 | -110.70** |
|  | right | 170–298 ms | 0.0032 | -134.66** |
| FH-vMMN | left | 209–245 ms | 0.0300 | -36.84* |
|  | right | 204–228 ms | 0.1618 | -3.73 |
| FN-vMMN | left | 188–261 ms | 0.0108 | -73.21* |
|  | right | 174–271 ms | 0.0004 | -202.71*** |
| HH-vMMN | left | 191–258 ms | 0.0182 | -52.63* |
|  | right | 195–231 ms | 0.0508 | -24.49 |
| HF-vMMN | left | none | none | none |
|  | right | 178–236 ms | 0.0130 | -57.34* |
| HN-vMMN | left | 195–314 ms | 0.0040 | -113.96** |
|  | right | 184–364 ms | 0.0002 | -252.17*** |

\**p* < 0.05, \*\**p* < 0.01, \*\*\**p* < 0.001

#### ANOVA

The active time window of vMMNs identified by cluster-based permutation testing partially overlaps with the period exhibiting condition differences (oddball vs. equal probability) in neural representations, as revealed by RSA. Based on the characterization of representational strength differences from RSA, we segmented the vMMN waveform into three contiguous time windows: 170–230 ms, characterized by differences in the intensity of neural representations of body expression type; 230–300 ms, highlighting differences in the intensity of neural representations of face-body consistency; and 300–360 ms, marked by the re-emergence of differences in the intensity of neural representations of body expression type. Consequently, we conducted separate ANOVAs within each of these distinct temporal intervals.

Within the time interval of 170 to 230 milliseconds. The results showed a significant main effect of body expression type (*F* [2, 62] = 3.939, *p* = 0.025, *η^2^_p_* = 0.113). Post hoc comparisons revealed that vMMNs evoked by compounds composed of neutral body (*M* = −1.086 μV, *SE* = 0.188) was more negative than that evoked by compounds composed of happy body (*M* = −0.503 μV, *SE* = 0.173) (*p* = 0.028). The main effect of facial expression type (*F* [1, 31] = 3.382, *p* = 0.075, *η^2^_p_* = 0.098) and the hemisphere (*F* [1, 31] = 2.841, *p* = 0.102, *η^2^_p_* = 0.084) were not significant. No other interactions were significant (0.116 < *ps* < 0.850).

Within the time interval of 230 to 300 milliseconds. The interaction between the facial expression type and the body expression type was significant (*F* [2, 62] = 3.277, *p =* 0.044, *η^2^_p_* = 0.096). Simple effect analysis showed that although both composed of fearful body, the amplitude of vMMN evoked by FF compounds (*M* = −0.844 μV, *SE* = 0.303) exhibited a significantly more negative response compared to that evoked by HF compounds (*M* = −0.148 μV, *SE* = 0.240) (*p =* 0.024); for the compounds composed of happy face, the vMMN evoked by HN stimuli (*M* = −1.167 μV, *SE* = 0.233) was more negative than that evoked by HF stimuli (*M* = −0.148 μV, *SE* = 0.240) (*p =* 0.004). The interaction effect between body expression type and hemisphere was also significant (*F* [2, 62] = 3.206, *p =* 0.047, *η^2^_p_* = 0.094). Subsequent simple effect analysis revealed that at left-hemisphere electrodes, face-body compounds depicting neutral body (*M* = −0.979 μV, *SE* = 0.195) evoked a larger vMMN amplitude than those depicting happy body (*M* = −0.184 μV, *SE* = 0.209) (*p =* 0.028). Moreover, the vMMN evoked by compounds consisting of happy body exhibited a lateralization effect, with greater amplitude over the right (*M* = −0.600 μV, *SE* = 0.239) hemisphere compared to the left (*M* = −0.184 μV, *SE* = 0.209) (*p =* 0.042). Other main effects and interaction effects were not significant (0.072 < *ps* < 0.810).

During the time window of 300 to 360 milliseconds, statistical analyses revealed that the main effect of body expression type was significant (*F* [2, 62] = 4.609, *p* = 0.014, *η^2^_p_* = 0.129). Post hoc comparisons revealed a larger vMMN amplitude for neutral-body compounds (*M* = −0.594 μV, *SE* = 0.193) than for happy-body compounds (*M* = −0.264 μV, *SE* = 0.208). The main effects of facial expression type (*F* [1, 31] = 0.018, *p* = 0.893, *η^2^_p_* = 0.001) and hemisphere (*F* [1, 31] = 0.490, *p* = 0.489, *η^2^_p_* = 0.016) were not significant. All interactions were also not significant (0.075 < *ps* < 0.964).

## Discussion

To meet the demands of social adaptation, the human brain has evolved the ability to implicitly process complex emotional signals from the external environment and prioritize important information. Current study aims to investigate how the brain responds to and represents unexpected facial and bodily expressions during the implicit processing of sequentially presented face-body compounds. Furthermore, we examine how environmental stability and emotional content modulate these neural responses and representations. First, our results reveal that in high stability environments, integrated emotional information, as indexed by consistency and valence difference, engages specific neural representations. Additionally, the body expression type, body valence, and face arousal maintain their own independent neural representation activities. Secondly, environmental stability significantly modulates the strength of neural representations for several attributes of face-body stimulus and even determines whether certain attributes (i.e., consistency, valence difference and face arousal) are represented at all. Furthermore, face-body expressions presented in a stable environment elicit stronger prediction error responses than those in a random environment, as indicated by distinct vMMN activities. Finally, although emotional content does modulate vMMN amplitude, the direction of this modulation is not entirely consistent with previous studies, which primarily attributed the effect to the threat level of emotional expressions.

The present study showed that in a high-stability environment (containing clear expectations), integrated representation of unexpected compounds could be detected. Consistency information is extracted as early as 70 ms after stimulus onset and continues to be processed until 560 ms. This period overlaps with the time courses of several ERP components (P1: 60–140 ms; N200: 200–300 ms; P300: 300–600 ms) that previous studies have reported to exhibit consistency effect (Meeren et al., 2005; Gu et al., 2013; Chen et al., 2021). Furthermore, the temporal generalization analysis revealed that, beyond the early time window (70–150 ms, aligning with the P1 component), consistency dimension has representational stability across all subsequent periods. The diagonal (chain-like) generalization pattern observed in the

TGM for the consistency dimension during the early stage reflects the dynamic encoding of consistency information in initial visual processing. In contrast, the subsequent emergence of an off-diagonal generalization pattern indicates that, within the temporal windows corresponding to the N200 and P300 components, consistency information has been fully encoded and is stably maintained. In addition to investigating the representation of consistency based on basic emotion theory, we also examined the specific neural representations of valence and arousal differences within the framework of the circumplex model of affect (Russell, 1980). The results indicated that valence difference is extracted within a time window of 400 to 450 ms, with its TGM exhibiting a sustained pattern during this period. Although no prior study has directly investigated how valence differences influence face–body integration, it has been reported that valence congruency between facial expressions and emotional context significantly modulates both the latency and amplitude of the P300 component (Diéguez-Risco et al., 2015; Herring et al., 2011; Lin et al., 2017; Aguado et al., 2019). Building on this, our findings offer more direct evidence that valence information from faces and bodies is fully integrated, encoded, and temporarily sustained during this processing stage. The absence of a specific neural representation for arousal difference admits two potential explanations. One possibility is a genuine lack of integration of arousal information. The other stems from the experimental design’s focus, which may have led to weak arousal differentiation among the stimuli, thereby obscuring its neural signature rather than confirming its absence.

In addition to integrating information, the brain also forms distinct neural representations for the emotion category and valence of bodily expressions under high-stability environmental conditions. These findings, combined with the observed neural representations of integrated information, collectively address the main part of the first research question we proposed, namely that the emotional information from faces and bodies indeed maintains independent neural representations while also forming integrated representations. In terms of temporal dynamics, the neural representation of body expression type emerged within a time window of 80–470 ms. This suggests that body expression type and face-body consistency are processed at similar speeds during early stages. Moreover, although their neural representations initially overlap and remain synchronized for a period, the representation specific to body expression type diminishes earlier than that of consistency. The valence information of bodily expressions is extracted after the emotional type and persists for a relatively short duration (140–180 ms). This time window notably precedes the period during which valence differences are represented. These temporal dynamics are consistent with the hierarchical model of face–body integration proposed by Hu et al. (2020), which suggests that emotional signals from the face and body are rapidly integrated into a unified “whole-person” representation. This process is supported by a functionally integrated neural network that spans from early visual areas (e.g., occipital face area, OFA, the extrastriate body area, EBA) to higher-level social brain regions (e.g., anterior temporal lobe, ATL). The early co-emergence of body expression type and face–body consistency supports their claim that integration begins at the perceptual stage, rather than emerging only during later cognitive evaluation. Furthermore, the sequential unfolding—where emotion category is encoded first, followed by transient valence extraction and sustained consistency processing—provides electrophysiological evidence for the theory’s proposed multi-stage architecture. Crucially, the coexistence of distinct (e.g., body-specific) and integrated (e.g., consistency-related) neural codes within this temporal cascade underscores that the brain simultaneously preserves modality-specific details and constructs a coherent cross-modal emotional percept, as central to Hu et al.’s framework. In summary, the findings obtained under high environmental stability address our first research question by providing insights into the temporal dynamics and interrelationship of partial and holistic neural representations of emotional information.

Following our discussion of the first research question, we now consider the second question introduced previously. This question first examines whether environmental stability modulates the neural representations identified in the present study, by comparing conditions of high versus low environmental stability. The results indicate that under conditions of low stability (equal-probability block), the corresponding temporal windows for the two types of integrated information (i.e., consistency and valence difference) were not detected, whereas distinct neural representations for these information types were observed under high stability.

Differences in the neural representation strength of consistency information between the two conditions emerged as statistically significant across a series of time windows in both the early (230–280 ms) and late phases (360–450 ms and 510–560 ms). Additionally, while neural representations of body expression type were detectable under low-stability, they exhibited significantly reduced strength in specific time windows (190–230 ms and 300–350 ms) relative to the high-stability condition. These findings confirm that environmental stability indeed modulates the neural representations underlying face-body emotion integration, and such modulation can be robustly explained within the theoretical framework of predictive coding (Friston, 2010; Van de Cruys et al., 2014). Within this framework, the brain operates as a continuous “prediction engine”, updating its internal models by computing the errors (i.e., PE) between sensory inputs and top-down predictions. However, not all prediction errors are of equal significance—in a complex and dynamic world, the brain must engage in meta-learning processes to discern which errors stem from genuine, learnable regularities in the environment (i.e., reducible uncertainty) and which merely reflect irrelevant noise (i.e., irreducible uncertainty). Under high-stability conditions, the recurrent presentation of standard stimuli establishes robust and reliable prior expectations, endowing prediction errors elicited by partial and holistic emotional features of deviant stimuli with high precision (weights), thereby effectively driving the corresponding neural representations. Conversely, in low-stability environments where all stimuli are presented with equal probability, the system fails to form stable statistical expectations. This leads to a dual deficit: higher-order relational features (i.e., consistency or valence difference) cannot be effectively extracted, and the neural responses to partial, low-level features are also substantially attenuated due to the absence of top-down predictive gain.

We observed significant vMMN responses evoked by various face-body expressions within the 170–360 ms time window. This finding further supports the view that environmental stability influences the integration of unexpected emotional information by modulating the precision of prediction errors. Such an interpretation is grounded in the well-established understanding of visual mismatch negativity (vMMN) as a neural correlate of prediction error signaling, as documented in previous studies (Friston, 2005; Baldeweg, 2006; Wacongne et al., 2011; Stefanics et al., 2018). Importantly, the equal probability control design adopted in the present study eliminates the influence of low-level physical attribute differences between stimuli (i.e., deviant and equiprobable stimuli are physically identical) and variations in refractoriness (i.e., different levels of repetition suppression) on the response magnitude of vMMN (Stefanics et al., 2014). Consequently, given that the only difference between deviant and equiprobable stimuli was the environmental stability of their presentation sequence, the observed differential neural activity can be more confidently attributed to stability-driven modulation of prediction error weighting. To further examine how environmental stability jointly modulates emotional information representation and prediction error precision, we subdivided the vMMN time window into distinct subintervals. This division was motivated by the fact that the overall window encompassed distinct intervals showing inter-sequence differences in the representational strength of either consistency or body expression type. We then examined the modulatory effects of emotional information on vMMN amplitude within each of these subintervals. The results indicated a significant interaction between facial and bodily expression type in modulating vMMN amplitude within the subinterval (230–300 ms) in which the representational strength of consistency was modulated by environmental stability. Additionally, during the subintervals (170–230 ms and 300–360 ms) over which the representational strength of body expression type was modulated by environmental stability, only body expression type itself showed a significant modulatory effect on vMMN amplitude. These findings suggest that environmental stability modulates the precision of prediction error responses to compound stimuli within an early time window. Specifically, it differentially and sequentially modulates the neural representational strength of isolated versus integrated emotional information during this period. This indicates that the observed variations in prediction error responses across distinct processing stages originate from differences in the precision of processing different types of information.

Finally, we turn to the second aspect of the second research question: how emotional content modulates prediction error responses. As noted in the preceding paragraph, environmental stability modulates the representational intensity of specific emotional information across different subintervals, a modulation that can also be reflected in the amplitude of vMMNs. Furthermore, our findings indicate that emotional content further modulates vMMN amplitude during specific subintervals, albeit not in the straightforward “negative bias” pattern commonly reported in the literature (Stefanics et al., 2012; Kovarski et al., 2017; Wu et al., 2017; Chen et al., 2020; Ding et al., 2019, 2022). Specifically, we found that face-body compounds containing neutral bodies evoked larger vMMN amplitudes than those with happy bodies during both the 170–230 ms and 300–360 ms time windows. Considering that the NN stimulus was designated as the expected face-body expression in the current study, these findings may be attributed to the compounds featuring neutral body paired with an emotional face yielding the most detectable prediction errors (where facial expressions specifically violated expectations), thereby amplifying vMMN responses. Furthermore, within the 230-300 ms time window, the prediction error response to the specific incongruent compounds HF was notably suppressed, as evidenced by a significantly smaller vMMN amplitude compared to the FF and HN stimuli. This indicates that the congruence between facial and bodily expressions does not directly modulate processing precision but is instead influenced by the specific emotional content. However, given the limited range of emotional categories included in the current study, the findings do not provide a complete characterization of the specific pattern through which emotional content modulates prediction error responses. In summary, emotional content does exert a modulatory influence on the prediction error response. However, this effect is complex, as it interacts with environmental stability and facial-body expression congruence, and exhibits changes in its modulatory pattern across different processing stages.

## Conclusion

Employing a passive oddball paradigm combined with representational similarity analysis, current study investigates the implicit integration mechanisms of face-body expressions. Anchored in predictive coding theory, it further explores how environmental stability modulates the implicit processing of such multimodal emotional signals. The findings reveal that the brain not only rapidly encodes emotions from individual body expressions but also forms integrated face-body emotional representations, especially under conditions of high environmental stability. This integration emerges as early as approximately 70 milliseconds after stimulus onset and continues into later stages of processing. Furthermore, environmental stability significantly modulates the representational strength of both component specific emotional information, from either the body alone, and holistic emotional information, combining face and body cues. These modulations elicit distinct visual mismatch negativity (vMMN) responses, which serve as indicators of prediction error. Importantly, the amplitude of these prediction error signals varied in a content specific manner, influenced by the specific emotional type expressed by the face and body. In summary, these findings enhance our understanding of whole person emotion perception by demonstrating that implicit emotional integration functions as a dynamic and inference driven process, governed by predictive coding mechanisms and refined by the statistical regularities of the environment.

## Data availability

Preprocessed EEG data supporting this study are publicly available in the Open Science Framework (OSF) repository at https://osf.io/2rxjv/ (EEG Data Files folder).

## Code availability

Analysis scripts for time-resolved decoding, representational similarity analysis, temporal generalization, and visual mismatch negativity analyses are publicly available in the same OSF repository at https://osf.io/2rxjv/ (Analysis Code folder).

## Acknowledgements

This study has been supported by the scientific and technological innovation 2030 - the major project of the Brain Science and Brain-Inspired Intelligence Technology (2021ZD0200500). This study also has been supported by the Regional Project of the National Natural Science Foundation of China (32360213) and supported by the Ministry of Education Industry-University Cooperation Collaborative Education Project (231103734173833).

## Author contributions

**Jianyi Liu:** Conceptualization; methodology; software; validation; formal analysis; investigation; data curation; writing - original draft; visualization; project administration. **Yan Chen:** Investigation; data curation. **Xueer Ma:** Investigation; resources. **Xiaobin Ding:** Conceptualization; writing - review & editing; supervision; funding acquisition.

